# Protein function prediction across T2T genomes via self-improving multimodal reasoning

**DOI:** 10.64898/2026.12.25.776583

**Authors:** Zirui Zeng, Zikun Yang, Lin Lin, Jingyi Yang, Jin Gao, Xiaoxi Wei, Qing Lu, Qiujin Xie, Dequan Wang, Yafei Mao

## Abstract

Telomere-to-telomere (T2T) genome assemblies resolve entire genes while leaving the functions of their products unknown. Here we introduce FARMER, a protein function prediction method combining multimodal evidence reasoning with agentic self-improvement. A specialised decision model ranks candidate Gene Ontology terms using evidence from sequence alignments, structural matches, protein language models and curated annotations. During development, agents analysed prediction errors and revised the rules for selecting evidence and ranking competing functions. With the retrieved proteins and decision model held fixed, validation mean Fmax across the three Gene Ontology aspects increased from 0.580 to 0.643. In predicting newly curated annotations for 1,279 held-out proteins, FARMER consistently improved upon its initial workflow and outperformed 20 baselines across four metrics (mean Fmax, 0.598 versus 0.529 for the strongest baseline). Across seven primate T2T assemblies, FARMER generated specific functional hypotheses for 832 of 1,878 poorly characterised protein records. Structural and embedding matches supported putative glycoside-processing activity for human KIAA2013, whose Swiss-Prot sequence match lacked specific molecular function annotations.

## Introduction

Large-scale sequencing has expanded the catalogue of protein-coding genes across the tree of life^1, 2^. In humans and other primates, telomere-to-telomere (T2T) assemblies now resolve coding loci in regions that earlier reference genomes left incomplete^3–6^, yet many of the encoded proteins lack functional annotation. Existing databases contain large numbers of poorly characterised proteins for which sequence similarity alone reveals little about function. Translating these uncharacterised sequences into specific, testable biological hypotheses therefore remains a major challenge.

Computational protein function prediction fundamentally relies on inferring function from existing evidence on known proteins. Such evidence can be drawn from multiple sources: sequence alignments identify homologues, structural searches recover a shared fold or domain when sequences have diverged, and protein language models (PLMs) retrieve related proteins through similarities in their learned representations^7–10^. Reference database records for these proteins contain rich curated text descriptions that are rarely exploited^11, 12^. Deep-learning models can learn sequence-to-function mappings from functional labels and text descriptions^13, 14^, though they typically require retraining or fine-tuning to keep pace with database updates. Retrieval-based inference allows newly reported experiments and revised records to be used directly for function prediction.

Realising the potential of retrieval-based inference requires models that can make use of multi-source evidence and text descriptions. Large language models (LLMs) can reason over textual descriptions in context^15, 16^, motivating recent reasoning-LLM and agentic approaches to protein annotation^17–19^. The emergence of specialised decision models enables direct candidate scoring and ranking from a given context^20^. In either case, prediction accuracy depends on what evidence is retained and how it is assembled. Recent work on biomedical AI agents and validation-driven workflow revision raises the possibility of improving these decisions as part of the prediction process itself^21–23^.

Here we introduce FARMER (**F**unction prediction through **A**gentic **R**ecursive improvement with **M**ulti-source **E**vidence-based **R**easoning), a protein function prediction method that integrates multi-source evidence and uses validation feedback to refine its workflow through multi-agent optimisation (Fig. 1). In an independent temporal evaluation of 1,279 proteins using newly curated Gene Ontology annotations from UniProt-GOA for reviewed UniProtKB/Swiss-Prot entries^11, 12^, FARMER ranked first among 21 methods on all four aggregate metrics. Applied to seven primate T2T genome assemblies, it yielded well-supported or tentative specific functional hypotheses for 832 poorly characterised protein records, including a possible glycoside-processing function for human KIAA2013 and a phospholipid-transfer function for a gorilla protein.

**Figure 1.**
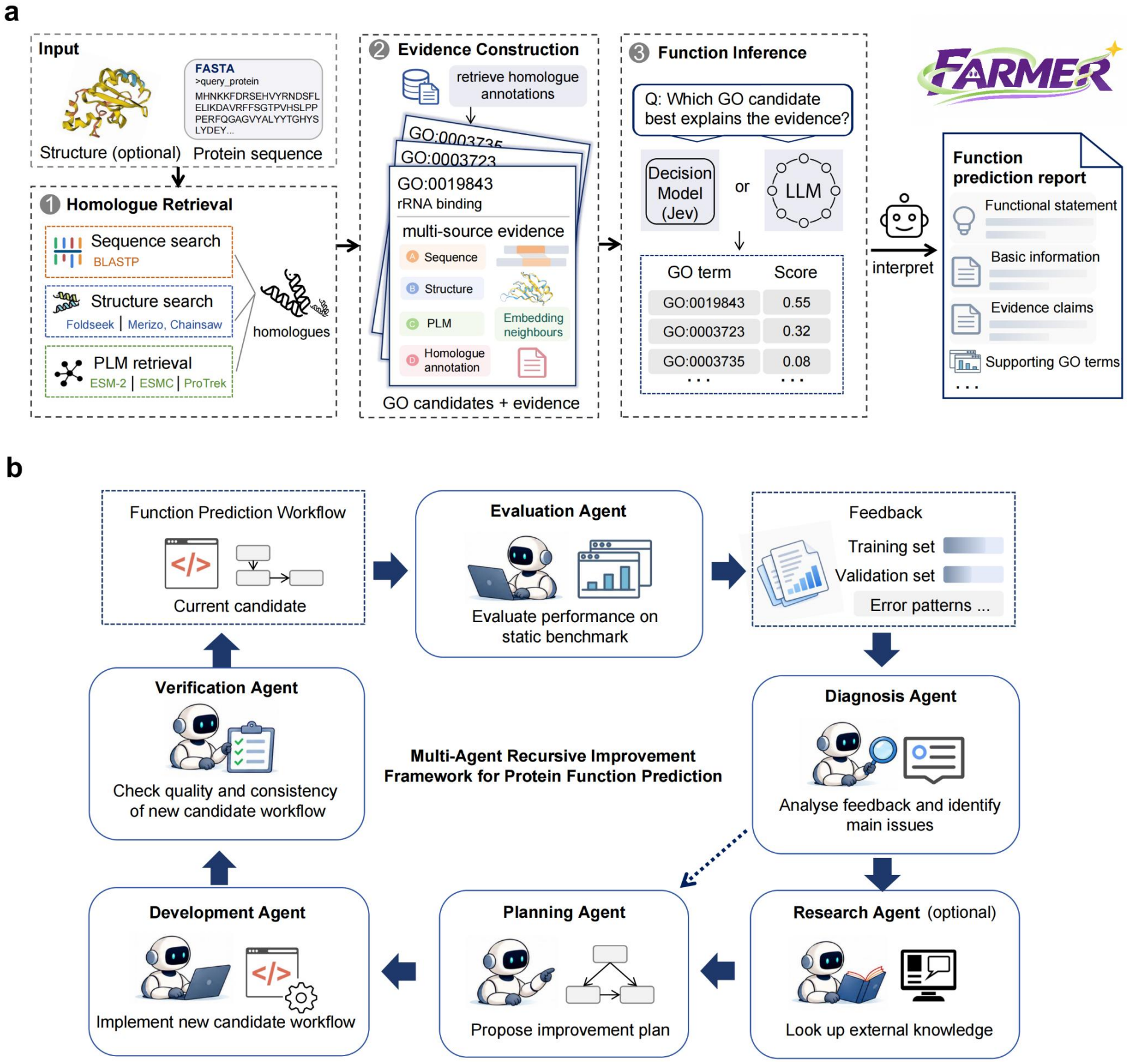
Overview of the FARMER workflow. **a**, Inner prediction workflow. Parallel sequence (BLASTP), domain-segmented structural (Merizo, Chainsaw and Foldseek) and protein language model (PLM; ESM-2, ESMC and ProTrek) searches retrieve homologues (1), whose database annotations are compiled into candidate Gene Ontology (GO) evidence cards (2). Candidate terms are scored per aspect by a decision model (Jev) or a large language model (LLM) (3) and summarised by a reporting agent. **b**, Outer multi-agent optimisation loop. Guided by training-set error patterns and validation metrics on a static benchmark, six modules (evaluation, diagnosis, optional literature research, planning, development and verification) iteratively revise and validate workflow versions.

## Results

### FARMER combines multimodal reasoning with agentic self-improvement

FARMER combines an inner multimodal prediction workflow with an outer multi-agent optimisation loop (Fig. 1). For each query protein, the inner workflow retrieves related proteins, compiles evidence for each candidate Gene Ontology (GO) term, scores and ranks the candidates and generates an evidence-linked functional report (Fig. 1a). During development, an outer multi-agent loop uses feedback on a fixed benchmark to iteratively revise how the inner workflow processes evidence (Fig. 1b).

The inner workflow orchestrates specialised retrieval tools in parallel across sequence, structure and learned representation modalities to identify candidate proteins (Fig. 1a; Methods). BLASTP^7^ retrieves sequence homologues. For structural retrieval, Merizo^24^ and Chainsaw^25^ first partition the query structure into candidate domains, after which Foldseek^8^ aligns both the full chain and individual domains. These domain-level alignments can therefore capture conserved functional modules even when the global folds diverge. For representation-based retrieval, the PLMs ESM-2^9^, ESM Cambrian (ESMC)^26^ and ProTrek^10^ identify nearest neighbours in representation space to capture functional associations beyond sequence or structural similarity.

FARMER summarises the evidence for each candidate GO term on an evidence card, recording which reference proteins and retrieval modalities support the term alongside selected excerpts from curated functional annotations. We compared two workflows that score and rank candidate terms separately for molecular function (MF), biological process (BP) and cellular component (CC). FARMER-LLM uses a general-purpose LLM to select supported terms and assign confidence levels, which are combined with initial evidence scores, whereas FARMER-Jev uses a decision model (Jev)^20^ to compare candidate evidence cards directly and assign relative support scores. Once the rankings are fixed, a reporting agent uses summaries of the top-ranked GO terms per aspect and their source records to generate a functional report presenting the predicted functions alongside their supporting evidence (Fig. 1a; Methods).

Rather than relying on a static pipeline, FARMER uses an outer multi-agent loop to iteratively refine the inner workflow during development. During optimisation, the outer multi-agent loop cycles through six modules: evaluation, diagnosis, literature research (optional), planning, development and verification (Fig. 1b; Methods). The evaluation agent calculates and reports aggregate performance metrics on the validation set to guide further optimisation, while exposing per-protein feedback only on the training set. Detailed validation results are strictly isolated from the development agent to prevent direct leakage of validation cases. The diagnosis agent compares training predictions against reference annotations to identify error patterns, consulting the literature research module when needed. Drawing on the history of previously evaluated versions, the planning agent then selects a workflow branch to extend and proposes a targeted revision. Finally, the development agent implements these proposed changes, and the verification agent runs automated checks before the revised workflow returns to evaluation. Optimisation runs for a predefined round budget, after which the version achieving the highest validation performance is selected as the base workflow.

### Decision models enable efficient recursive improvement of function prediction

We evaluated both FARMER-LLM and FARMER-Jev on a temporal prediction task using reference databases frozen at T_0_ (4 September 2025) to predict newly curated GO annotations from UniProt-GOA for reviewed UniProtKB/Swiss-Prot entries at T_1_ (29 July 2026)^11, 12^. The 110-protein development set was randomly split into 50 training and 60 validation proteins (Methods). From the initial workflow (R0) to round four (R4), validation mean Fmax across MF, BP and CC increased from 0.5810 to 0.6210 for FARMER-LLM and from 0.5802 to 0.6005 for FARMER-Jev (Fig. 2a). Although FARMER-Jev slightly trailed FARMER-LLM at R4, it reduced mean per-protein inference time from prepared evidence by 94.9% (2.845 s versus 56.321 s) and cost by 98.9% (US$0.0019 versus US$0.1668) across the 110 development proteins, making extended multi-round optimisation practical (Fig. 2a; Methods).

**Figure 2.**
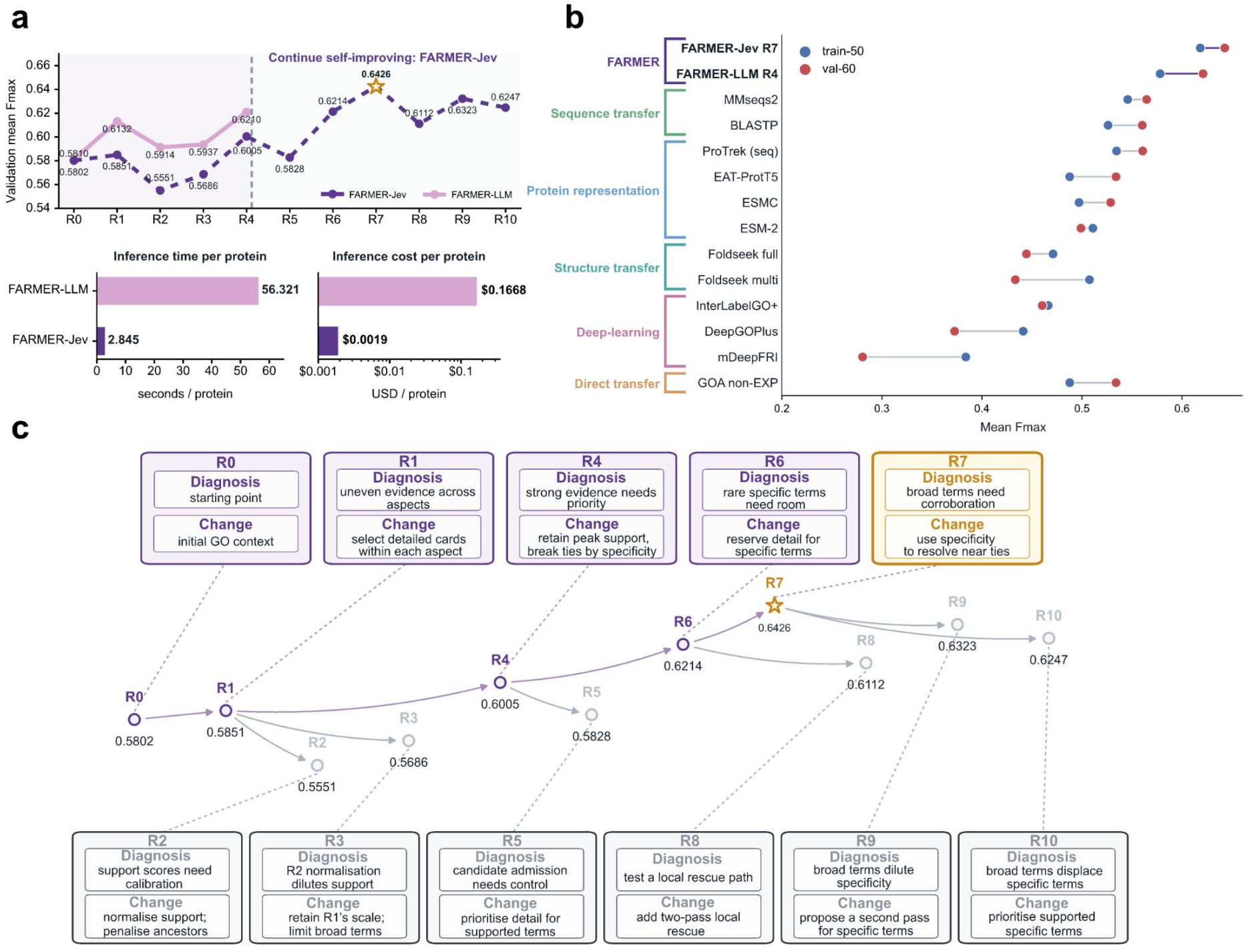
Iterative optimisation and efficiency of FARMER. **a**, Top: validation mean Fmax across optimisation rounds (*n* = 60 validation proteins) for FARMER-LLM (pink) and FARMER-Jev (purple); the dashed line at R4 marks the transition to Jev-only optimisation, and the gold star indicates the selected workflow (R7; mean Fmax = 0.6426). Bottom: mean per-protein inference time and cost (US$, log scale) from prepared evidence at R4 (*n* = 110 development proteins). **b**, Mean Fmax of FARMER-Jev R7 and FARMER-LLM R4 versus representative existing methods across five categories on the training (*n* = 50, blue) and validation (*n* = 60, red) sets (Foldseek: full, full-chain; multi, multiscale). **c**, Version-branching trajectory of FARMER-Jev across rounds R0–R10. Callout boxes summarise the agents’ diagnoses and proposed revisions; purple arrows trace the lineage to R7 (gold star), and grey branches indicate other versions.

We therefore selected Jev as the core model and extended optimisation through round 10 (R10). Validation mean Fmax peaked at 0.6426 at R7, a 10.8% relative gain over R0 that surpassed FARMER-LLM at R4 (Fig. 2a). R7 also exceeded the strongest existing method, MMseqs2^27^, on both the training set (mean Fmax, 0.6182 versus 0.5457) and the validation set (0.6426 versus 0.5646; Fig. 2b).

Tracing the optimisation trajectory across R0–R10 shows how revisions to evidence presentation and candidate ranking drove these gains while upstream retrieval remained fixed (Fig. 2c). Along the lineage leading to R7, R1 selected candidates for detailed evidence within each GO aspect (validation mean Fmax, 0.5851). R4 retained the strongest support score and used term specificity to break ties (0.6005). R6 selected representative matches by similarity and coverage and reserved space for detailed evidence on specific terms (0.6214). R7 prioritised specific or corroborated terms for detailed evidence and used specificity and support to resolve near ties (0.6426). Branches that lowered validation performance (R2–R3 and R5) were abandoned; the loop instead backtracked to stronger earlier versions, deriving R4 from R1 and R6 from R4. Subsequent rounds (R8–R10) did not surpass R7. Overall, these iterations show that using term specificity and corroboration to guide evidence allocation and tie-breaking improved performance. We therefore selected R7 as the base workflow for downstream evaluation and application (Methods) and refer to it as FARMER below.

### FARMER outperforms existing methods on an independent benchmark

We evaluated FARMER against 20 existing methods on a held-out test set (n = 1,279 proteins) distinct from the 110 development proteins, using the same T_0_-to-T_1_ protocol (Methods). FARMER achieved a mean Fmax of 0.598, outperforming the strongest existing method, BLASTP identity (0.529, tied to three decimal places with DIAMOND and MMseqs2 identity; Fig. 3a). It also ranked first on mean area under the precision–recall curve (mean AUPR, 0.558), mean information-accretion-weighted Fmax (mean IA-wFmax, 0.594) and the complement of normalised minimum semantic distance (1 − overall nSmin, 0.680). Across all 21 methods, mean Fmax correlated closely with these three metrics (Spearman ρ = 0.982, 0.984 and 0.937, respectively; Fig. 3b), indicating the robust performance of FARMER across evaluation metrics. FARMER also consistently outperformed its initial workflow (R0) across all four metrics under three retrieval settings, raising mean Fmax from 0.591 to 0.598 and mean AUPR from 0.541 to 0.558 under the main benchmark setting, with larger gains under broader retrieval (mean Fmax, 0.598 versus 0.579; Supplementary Fig. 1a).

**Figure 3.**
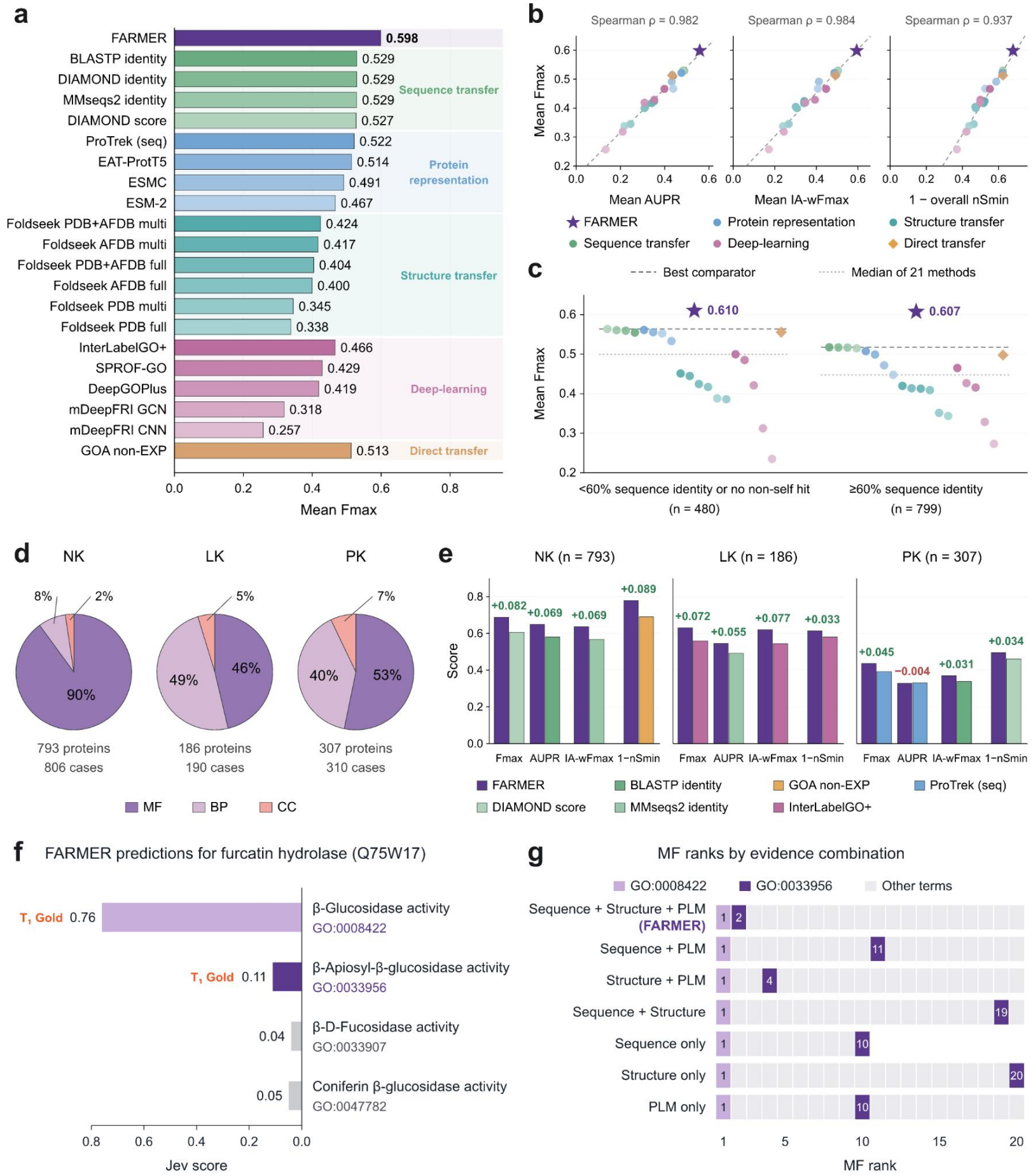
Benchmark evaluation of FARMER on 1,279 independent test proteins. **a**, Mean Fmax of FARMER (FARMER-Jev R7) and 20 existing methods grouped by category (Foldseek: full, full-chain; multi, multiscale; AFDB, AlphaFold DB). **b**, Mean Fmax versus mean AUPR, mean IA-wFmax and 1 − overall nSmin across all 21 methods (dashed lines, linear fits to the 20 existing methods). **c**, Mean Fmax stratified by maximum non-self BLASTP identity to T_0_ Swiss-Prot (<60% or no hit, *n* = 480; ≥60%, *n* = 799). **d**, GO aspect composition of evaluated protein–aspect cases in the no-knowledge (NK), limited-knowledge (LK) and partial-knowledge (PK) regimes. **e**, FARMER versus the strongest existing method across metrics in each regime; values above bars denote FARMER minus the best comparator. **f**, **g**, Furcatin hydrolase (Q75W17) case study: top four FARMER MF predictions with T_1_ gold-standard matches (**f**; GO:0033907 outranks GO:0047782 under the near-tie rule) and MF ranks of GO:0008422 and GO:0033956 across seven modality combinations (**g**).

FARMER achieved the highest mean Fmax in both high- and low-sequence-similarity tiers (Fig. 3c). When targets were grouped by maximum non-self BLASTP identity to T_0_ Swiss-Prot references, FARMER reached a mean Fmax of 0.610 in the low-similarity tier (<60% identity or no non-self hit; n = 480), compared with 0.564 for DIAMOND score^28^, and 0.607 in the high-similarity tier (≥60% identity; n = 799), compared with 0.517 for BLASTP identity.

We next grouped protein–aspect pairs by their eligible T_0_ annotations into no-knowledge (NK; no annotations in any GO aspect), limited-knowledge (LK; annotated only in other aspects) and partial-knowledge (PK; already annotated in the evaluated aspect) regimes (Fig. 3d; Methods). FARMER ranked first in 11 of the 12 regime-by-metric comparisons (Fig. 3e). In the NK and LK regimes, where the evaluated aspect lacked eligible T_0_ annotations, FARMER led across all four metrics, reaching Fmax values of 0.688 (versus 0.606 for DIAMOND score) and 0.631 (versus 0.559 for InterLabelGO+^29^), respectively. In the PK regime, FARMER remained first on three metrics, including Fmax (0.436 versus 0.391 for ProTrek (seq)), and trailed ProTrek slightly only on AUPR (0.328 versus 0.332).

Across the held-out test set, integrating sequence, structure and PLM evidence achieved the highest mean Fmax (0.598) and mean AUPR (0.558) among all seven modality combinations, well above the strongest single modality (mean Fmax, 0.522 for sequence alone; Supplementary Fig. 1b). A case study of furcatin hydrolase (UniProtKB Q75W17) illustrates how this integration helps prioritise specific functions (Fig. 3f, g). Under the full workflow, the top two MF predictions both matched the newly added T_1_ gold-standard annotations, with the broader parent term β-glucosidase activity (GO:0008422; Jev score, 0.76) ranking first and the experimentally annotated specific term β-apiosyl-β-glucosidase activity (GO:0033956; 0.11) second (Fig. 3f). When one or more modalities were removed, however, GO:0033956 dropped to rank 4 using structure and PLM alone and to ranks 10–20 across all other ablated combinations (Fig. 3g; Methods).

### Function prediction for uncharacterised proteins across seven primate T2T genomes

Characterising the protein-coding repertoire of primate T2T genomes is important for understanding human genetics and primate evolution, yet many coding loci remain functionally unresolved. We therefore applied FARMER to T2T genome assemblies from humans and six other primate species. Starting from 681,173 protein-coding records, we first removed entries that either matched annotated references above sequence-search thresholds or carried explicit functional annotations in UniProt as identified by a language model (Methods). Subsequent within-species deduplication of identical sequences and filtering by predicted structural confidence retained 1,878 uncharacterised candidates (Fig. 4a; Methods).

**Figure 4.**
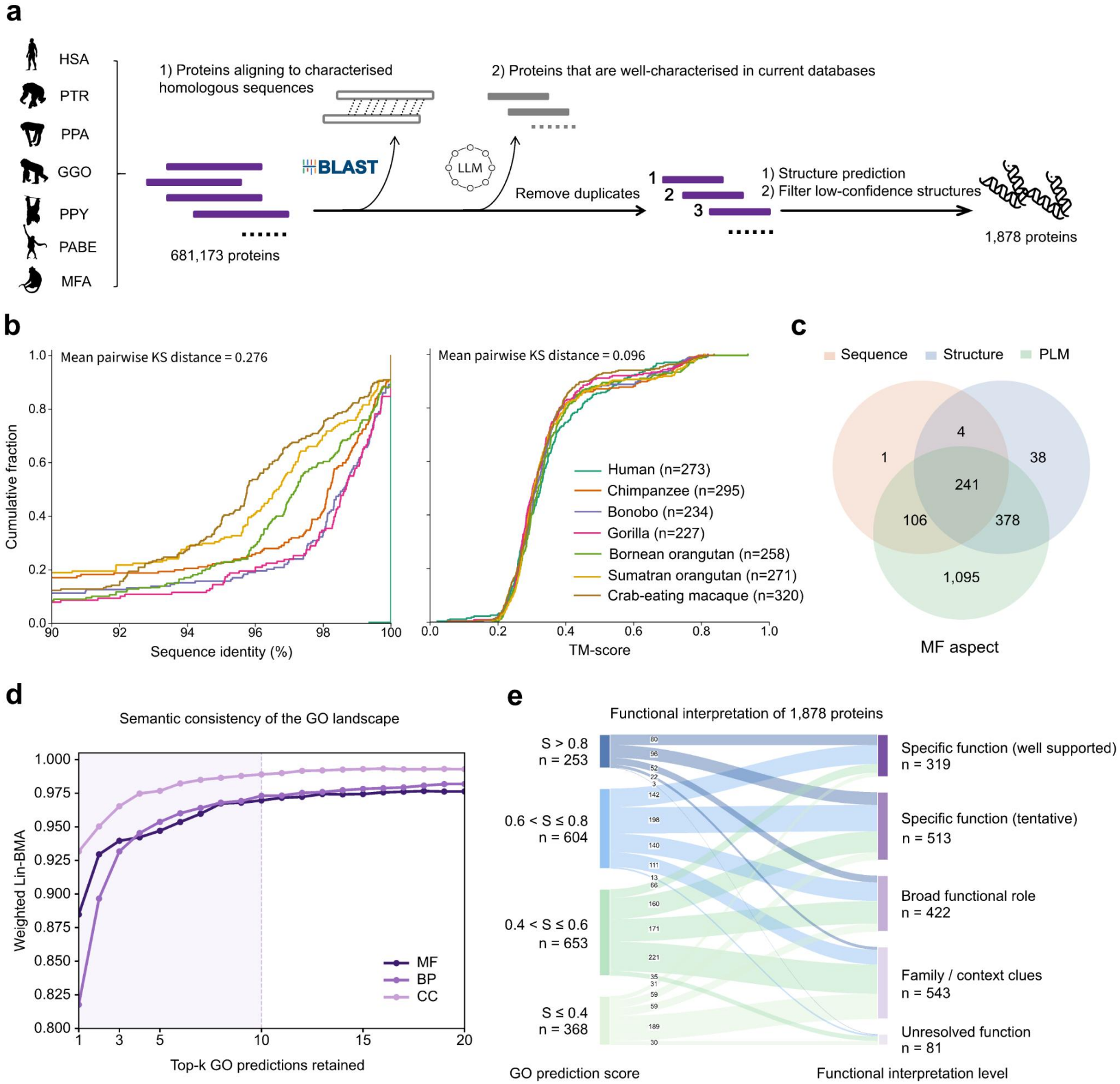
Functional annotation of 1,878 uncharacterised primate proteins. **a**, Filtering pipeline narrowing 681,173 protein-coding records across seven primate telomere-to-telomere (T2T) assemblies (HSA, human; PTR, chimpanzee; PPA, bonobo; GGO, gorilla; PPY, Bornean orangutan; PABE, Sumatran orangutan; MFA, crab-eating macaque) to 1,878 candidates. **b**, Empirical cumulative distributions of top-hit BLASTP identity (left; 90–100% shown) and best structural match (right; lower of query- and target-normalised TM-scores) against human references across all seven species; mean pairwise Kolmogorov–Smirnov (KS) distances are computed across the 15 non-human primate pairs (*n* = 1,035 queries with hits in both modalities). **c**, Modality support (sequence, structure and PLM) across the top three predicted MF terms per protein (*n* = 1,863 with GO predictions). **d**, Mean weighted Lin-BMA semantic consistency of top-*k* GO predictions across 250 identical-sequence pairs (dashed line, *k* = 10). **e**, Mapping of maximum MF or BP score intervals (*S*) to the five functional interpretation levels (*n* = 1,878; 15 proteins without GO predictions set to *S* = 0).

We next compared sequence and structural conservation across the primate assemblies (with human shown as reference; Fig. 4b; Methods). Sequence-identity distributions shifted markedly across species, whereas structural TM-score distributions remained closely aligned across lineages. Among the 1,035 non-human primate queries with valid hits in both modalities, the mean pairwise Kolmogorov–Smirnov distance across all 15 species pairs was 0.276 for sequence identity versus 0.096 for structural similarity. Structural similarity to human proteins thus varied far less across species than sequence identity.

FARMER returned GO predictions for 1,863 of the 1,878 candidates (99.2%). For the remaining 15, the retrieved records supplied no transferable GO terms. For each protein, we identified the sources of evidence supporting up to three top-ranked MF terms (Fig. 4c). In 1,511 of 1,863 proteins (81.1%), none of these terms had sequence-alignment support; evidence came from both structure and PLM searches for 378 proteins, from structure alone for 38 and from PLM searches alone for 1,095. For 241 proteins, support across the leading MF terms spanned all three modalities. We assessed the semantic consistency of GO predictions across 250 pairs of records with identical amino acid sequences from different assemblies. Across all three GO aspects, semantic consistency (weighted Lin-BMA) of the top-k prediction profiles increased rapidly with k and plateaued near k = 10, reaching 0.970 for MF, 0.973 for BP and 0.989 for CC (Fig. 4d; Methods).

For the 1,863 records with predictions, the reporting agent received summaries of up to 10 top-ranked terms per GO aspect. We classified the reports using a common five-level rubric and assigned the 15 records without predictions to the unresolved category (Methods). Of all 1,878 records, 319 were classified as specific function (well supported) and 513 as specific function (tentative), totalling 832 (44.3%). Of the remainder, 422 were classified as broad functional role, 543 as family/context clues and 81 as unresolved function (Fig. 4e). The share of records with well-supported or tentative specific functions rose from 24.5% (90 of 368) for candidates with a maximum MF or BP score ≤0.4 to 69.6% (176 of 253) for those scoring >0.8. Higher prediction scores thus align closely with reports assigned to the more specific functional levels, helping prioritise candidates for experimental follow-up.

### Representative functional predictions for uncharacterised primate proteins

FARMER generated functional reports for 1,863 primate protein-coding gene products, each pairing query details and a concise interpretation with top-ranked GO predictions and supporting sequence, structure and PLM evidence (Fig. 5). In the report for human KIAA0825 (XP_054208400.1), for example, sequence searches retrieved only uncharacterised homologues (Fig. 5a), whereas a local structural match to SEC15 and ProTrek neighbours linked to exocytosis and Golgi-to-plasma-membrane transport suggested an exocytosis-related role. An independent preprint reported that KIAA0825 regulates cell-surface presentation of the insulin receptor and its sorting into extracellular vesicles in hepatocytes^30^, consistent with a role in vesicle trafficking.

**Figure 5.**
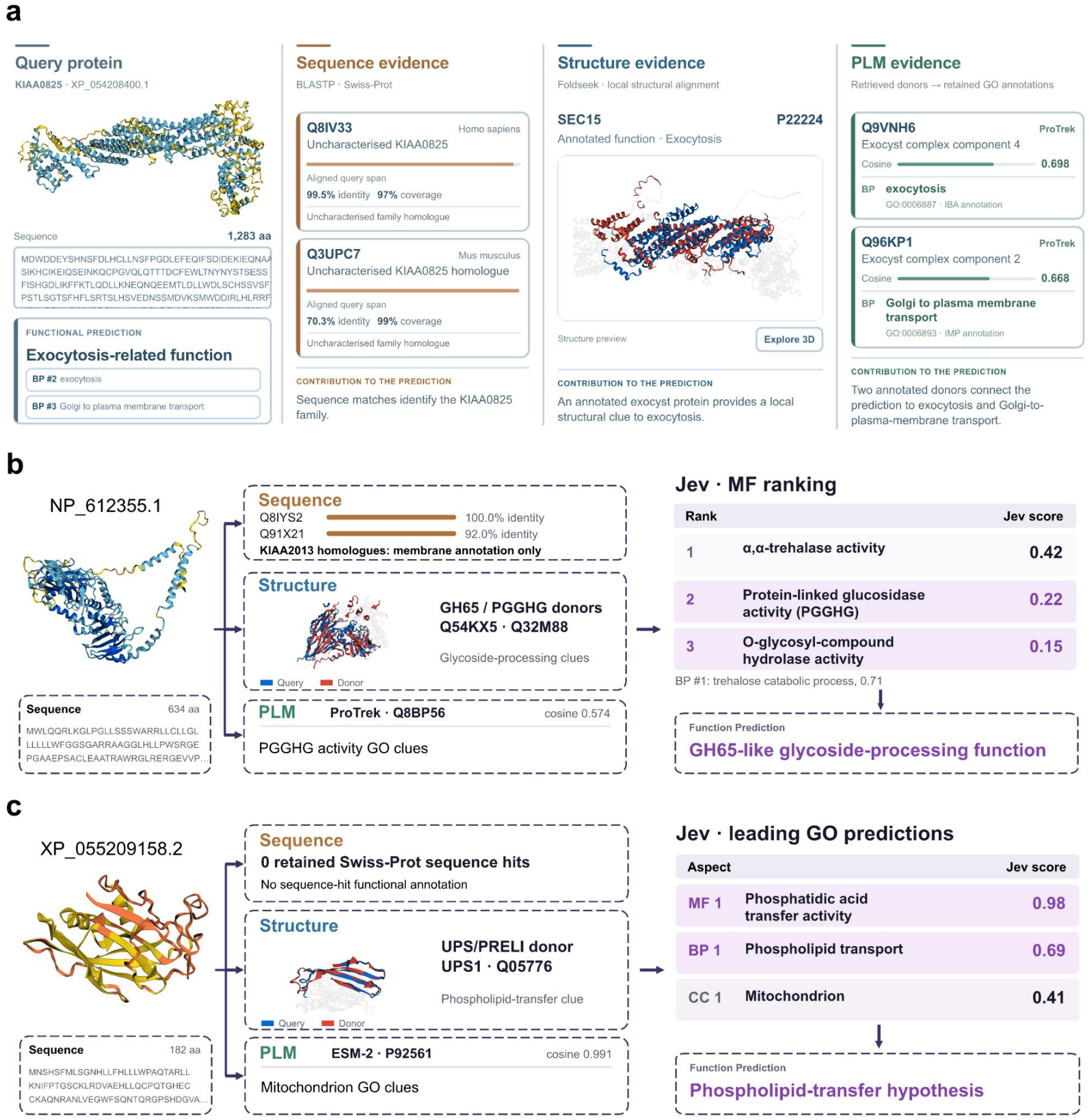
Case studies of uncharacterised primate proteins supported by multi-source evidence. **a**, Adapted from the functional report for human KIAA0825 (XP_054208400.1), showing target metadata, the exocytosis-related functional conclusion with biological process (BP) predictions and the sequence, local structural and PLM evidence panels. **b**, Candidate GH65-like glycoside-processing function for human KIAA2013 (NP_612355.1). Sequence homologues, superposed query and reference structures and a PLM neighbour (left) are shown alongside the three highest-ranked molecular function (MF) predictions, the leading BP prediction and the functional interpretation (right). **c**, Mitochondrial phospholipid-transfer hypothesis for gorilla XP_055209158.2, showing the multi-source evidence summary (zero retained Swiss-Prot sequence hits, superposed query–donor structures and PLM neighbour; left) alongside the top-ranked Jev predictions across MF, BP and cellular component (CC) and final functional statement (right).

Two further examples highlight promising predictions among the candidates with functional hypotheses. For human KIAA2013 (NP_612355.1), sequence matches including Q8IYS2 and Q91X21 suggested membrane association but lacked specific molecular function annotations (Fig. 5b). Structural matches included glycoside hydrolase family 65 (GH65) protein-linked glucosidase (PGGHG) donors (Q54KX5 and Q32M88), and a ProTrek neighbour (Q8BP56) provided an additional PGGHG link. Accordingly, the top three MF predictions were α,α-trehalase activity (score, 0.42), protein-linked glucosidase activity (GO:0047402; 0.22) and O-glycosyl-compound hydrolase activity (0.15), pointing to a GH65-like glycoside-processing function.

For the gorilla T2T protein XP_055209158.2, FARMER retained no Swiss-Prot sequence hits (Fig. 5c). Local structural matches, including the UPS/PRELI protein UPS1 (Q05776), suggested phospholipid transfer, and an ESM-2 neighbour (P92561) provided a clue to mitochondrial localisation. Phosphatidic acid transfer activity (0.98), phospholipid transport (0.69) and mitochondrion (0.41) ranked first in MF, BP and CC, respectively. Together, these predictions suggest a testable role in phospholipid transfer.

## Discussion

Functional annotation of newly assembled genomes is often limited less by the absence of computational hits than by the difficulty of turning partial or ambiguous matches into clear conclusions. Here we show that FARMER addresses this bottleneck by combining cross-modal evidence retrieval, a specialised decision model and validation-driven workflow optimisation. In the independent temporal benchmark, it ranked first on all four aggregate metrics, and across seven primate T2T assemblies it generated well-supported or tentative specific functional hypotheses for 832 poorly characterised protein records.

These results highlight a promising paradigm that pairs specialised decision models with agentic self-improvement. Protein function prediction requires integrating multi-source evidence and choosing among competing candidates, which aligns well with the capabilities of these models. Performance still depends on how evidence is selected, combined and structured, often requiring extensive heuristic tuning. The efficiency of decision models enables a multi-agent self-improvement loop to refine context construction and evidence organisation more readily, without modifying the underlying models. FARMER also draws on the rich curated text in existing databases, which often contains broad or incomplete functional descriptions. By integrating complementary evidence across modalities, FARMER can prioritise specific functional hypotheses even when individual reference annotations are incomplete. The retrieval-based design further allows FARMER to adapt naturally to database updates.

Determining the functions of proteins encoded in primate T2T genomes is important for understanding primate evolution, yet even across the extensively annotated human genome and its close relatives, many coding loci remain functionally unresolved. Across seven primate T2T assemblies, FARMER generated concrete biological hypotheses for proteins that lack sequence-based annotation, turning remote structural and PLM signals into specific experimental targets. For example, inferring a putative GH65-like glycoside-processing function for human KIAA2013 offers a clear direction for enzymatic validation at a long-uncharacterised locus. Likewise, for human KIAA0825, structural and representation evidence pointed to an exocytosis-related role despite the absence of informative sequence hits, while an independent preprint on insulin receptor sorting in hepatocytes^30^ supports the broader link to vesicle trafficking. Extending the workflow to non-human primates, FARMER predicted a possible phospholipid-transfer role for a gorilla protein. Beyond primates, FARMER could be extended to microbial genomes, environmental metagenomes and other understudied lineages, where sequence divergence is higher and many predicted proteins lack annotated sequence homologues. Combining multimodal evidence within an iteratively optimised workflow offers a promising approach to generating testable functional hypotheses across these datasets.

Despite these gains, several aspects of FARMER warrant further development. First, candidate GO terms are drawn solely from annotations on matched reference proteins, so FARMER cannot yet propose a new term from free-text descriptions when no neighbour carries that exact label. Allowing the workflow to infer candidate terms directly from reference text alongside sequence or structural cues could broaden coverage. Second, predictions currently treat each protein in isolation, whereas a protein can perform different roles across tissues or physiological states. Incorporating biological context, such as expression profiles or cellular environment, would bring these predictions closer to experimentally observed function. Third, our self-improvement loop held upstream retrieval fixed and focused on how retrieved evidence was processed downstream. Extending this loop to earlier stages, such as tool selection and retrieval, may make better use of coordinated multi-agent optimisation. In addition, representation-based retrieval may introduce misleading evidence when embedding similarity does not reflect functional relatedness. Combined with targeted experiments, such self-improving methods have the potential to narrow the gap between complete genome assemblies and verified protein functions.

## Methods

### FARMER prediction workflow

The FARMER-Jev workflow used for downstream evaluation comprises three stages: reference protein retrieval, evidence-based GO ranking and functional report generation.

#### Reference protein retrieval

Sequence retrieval used BLASTP^7^ against UniProtKB/Swiss-Prot^12^ (E-value ≤ 10^−5^). In the temporal benchmark, up to 8 hits per query were retained after ranking by ascending E-value. For structure retrieval, query structures were segmented independently with Merizo and Chainsaw (confidence cutoff 0.4)^24, 25^. In the temporal benchmark, Foldseek^8^ searched each full chain and retained domain against PDB100^31^ and AlphaFold DB Swiss-Prot^32^. Hits with Foldseek probability p_ℎ_ ≥*0.3* were ranked by

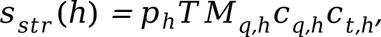

where *TM*_q,ℎ_ is the query-normalised TM-score and *c*_q,ℎ_ and *c*_t,ℎ_ are query and target coverage fractions. For each full-chain or domain search per database, up to 8 hits were retained after deduplicating by PDB entry or UniProt accession. For PLM representation retrieval, full-length sequences were embedded with ESM-2, ESM Cambrian (ESMC) and ProTrek^9, 10, 26^, and Swiss-Prot proteins were ranked by cosine similarity of L2-normalised embeddings to retain the top 20 neighbours per PLM. Per-modality retention limits are configurable across downstream tasks.

#### Evidence integration and GO ranking

To compile functional evidence for each query, we retrieved UniProt functional descriptions and GO annotations for the top sequence and structure hits (up to 16 unique proteins by default), alongside GO annotations from the PLM neighbours. For each candidate term, we grouped sequence and structural matches by UniProt accession and PLM matches separately by donor identifier. Each evidence card summarised the supporting evidence, and selected cards included details from a representative reference protein. Within each GO aspect, Jev compared these evidence cards based on their supporting proteins, cross-modality match quality and key functional notes to assign relative support scores^20^. When an aspect exceeded 70 candidates, terms were scored in batches, and top candidates from each batch were rescored together for the final ranking. By contrast, FARMER-LLM selected supported terms from a shortlist of candidates, cited supporting records and assigned confidence levels. A fixed rule combined these judgements with initial evidence scores to produce GO scores.

#### Functional report generation

The top 10 ranked GO terms per aspect were summarised and provided to the reporting agent to generate an evidence-linked functional report. During this process, GO terms, scores and ranks remained fixed, and the agent could trace back to reference protein records when needed. In the primate T2T analysis, an automated agent assessed each generated report using a standardised five-level rubric, classifying records as specific function (well supported), specific function (tentative), broad functional role (general activity or process), family/context clues (family, domain or cellular context only) or unresolved function (no informative lead).

### Recursive improvement

Within each optimisation campaign, recursive improvement refined how upstream evidence was selected, integrated and presented to the scoring model, while holding the retrieved evidence, development split, scoring model and evaluator fixed. FARMER-LLM and FARMER-Jev were optimised independently using the same development split and evaluation protocol. FARMER-LLM, the recursive improvement agents and the reporting agent all used GPT-6.1 Sol with high reasoning effort. To compare efficiency at R4 across the 110 development proteins, inference time and cost were measured from prepared evidence to GO predictions: per-protein inference time was averaged from stage logs (FARMER-LLM) or run-to-output timestamps (FARMER-Jev), and per-protein cost was derived from token usage at US$2 and US$10 per million uncached input and output tokens (FARMER-LLM) or online billing records (FARMER-Jev). Based on validation performance on the development set, round seven (R7) of FARMER-Jev was selected as the base FARMER workflow for downstream evaluation and application, with optional ontology input and per-modality retention limits configurable by task.

### Temporal benchmark construction

Following CAFA and LAFA^33, 34^, we constructed a temporal benchmark to evaluate the prediction of GO annotations newly curated by T_1_ (29 July 2026) using reference data frozen at T_0_ (4 September 2025). All reference databases and annotations were frozen at T_0_, including UniProtKB/Swiss-Prot 2025_03 for sequence and PLM representation retrieval, PDB100 (250101) and AlphaFold DB Swiss-Prot v5 for structure retrieval, and the T_0_ UniProt-GOA snapshot for annotations^12, 32^. PLM representation retrieval used pretrained checkpoints released before T_0_: ESM-2 (650M; 2022), ESM Cambrian (600M; 2024) and ProTrek (650M; 2024)^9, 10, 26, 35, 36^.

The T_1_ gold standard used reviewed sequences from UniProtKB/Swiss-Prot 2026_02 and the UniProt-GOA release of 29 July 2026, retaining non-NOT annotations with evidence codes EXP, IDA, IPI, IMP, IGI, IEP, HTP, HDA, HMP, HGI, HEP, IC or TAS. Annotations at both T_0_ and T_1_ were mapped to the frozen T_0_ ontology (22 July 2025 release)^11^, propagated to ancestors along *is_a* and *part_of* relations and stripped of ontology roots; newly added terms G_i_ for each protein–aspect pair i were defined as propagated T_1_ terms absent at T_0_. Only protein–aspect pairs with at least one new term were scored. The 110-protein development set was randomly split into 50 training and 60 validation proteins, and a held-out test set of 1,279 non-overlapping proteins was constructed under the same protocol. All query structures matched their sequences exactly.

### Benchmark evaluation and stratification

#### Baseline methods

Transfer baselines drew non-NOT annotations (including computationally inferred terms) from the frozen T_0_ UniProt-GOA snapshot. For each GO term, we retained the maximum score across supporting hits, using fractional sequence identity for BLASTP, DIAMOND and MMseqs2 identity, the bit score divided by the query’s highest bit score for DIAMOND score and the alignment TM-score multiplied by query coverage for Foldseek (with multiscale variants using the same Merizo and Chainsaw domain segmentation methods and 0.4 confidence cutoff as FARMER). ESM-2, ESMC and ProTrek (sequence encoder) each transferred the maximum supporting cosine similarity across their 20 nearest neighbours, whereas EAT-ProtT5^37, 38^ transferred annotations from its single Euclidean nearest neighbour with a score of 1. The GOA non-EXP baseline assigned a score of 1 to eligible non-experimental T_0_ annotations of the query accession itself. Pretrained deep-learning predictors (DeepGOPlus^13^, InterLabelGO+^29^, SPROF-GO^39^ and mDeepFRI^40, 41^) used their respective pretrained models and reference resources.

We evaluated FARMER alongside 20 existing protein function prediction methods on the 1,279-protein held-out test set using a unified evaluation pipeline. To enforce the GO true-path rule under the complete frozen T_0_ ontology, predicted scores for each method were propagated to all non-root ancestor terms by assigning each term the maximum score among itself and its descendants. Pre-existing eligible T_0_ annotations (supported by the 13 gold-standard evidence codes) were then masked from both the gold standard and predictions so that only newly acquired terms were scored.

For each GO aspect and score threshold τ (scanned from 0.01 to 1.00 in steps of 0.01), let *P*_i_ (*τ*) be the propagated, root-removed prediction set for protein–aspect pair i, *H*_i_ (*τ*) = *P*_i_ (*τ*) ∩ *G*_i_, *I* the set of evaluated pairs and *I_+_* (*τ*) the subset with at least one predicted term. Precision, recall and Fmax were calculated as

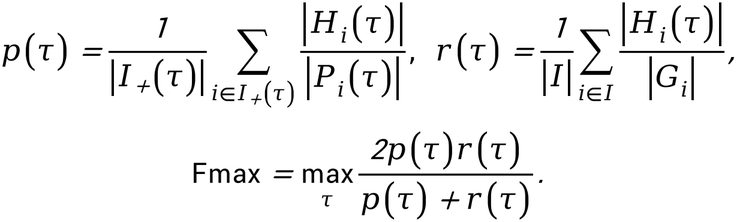

Area under the precision–recall curve (AUPR) was computed by trapezoidal integration across thresholds, starting from (recall = 0, precision = 1). Information accretion (IA)-weighted Fmax (IA-wFmax) used frozen T_0_ IA weights from LAFA^34^ to weight each term set as *W* (*A*) = Σ_*t*∈*A*_ *IA* (*t*), maximising the harmonic mean of IA-weighted precision and recall across *τ*. Fmax, AUPR and IA-wFmax were averaged equally across MF, BP and CC (reported as mean Fmax, mean AUPR and mean IA-wFmax). Overall normalised minimum semantic distance (nSmin) pooled terms across all evaluated aspects for each protein j, where *G*_j_ and *P*_j_ (*τ*) denote the pooled gold-standard and predicted term sets at threshold *τ*:

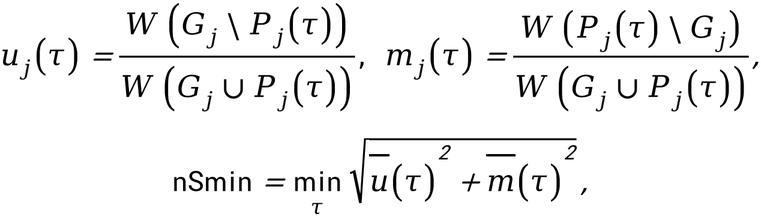

where ū (*τ*) and m̄ (*τ*) denote the means of *u*_j_ (*τ*) and *m*_j_ (*τ*) across proteins. We report *1*− nSmin so that higher values indicate better performance.

To assess generalisation, targets were stratified by sequence similarity and prior knowledge. Sequence-similarity tiers (<60% or no non-self hit versus ≥60% identity) were defined by each target’s maximum non-self BLASTP identity to T_0_ Swiss-Prot. Prior-knowledge regimes were assigned to each protein–aspect pair based on its eligible GO annotations at T_0_: no knowledge (NK), for proteins with no annotations in any of the three GO aspects at T_0_; limited knowledge (LK), for proteins lacking annotations in the evaluated aspect at T_0_ but annotated in at least one other aspect; and partial knowledge (PK), for proteins already annotated in the evaluated aspect at T_0_.

To assess the contribution of individual evidence modalities, we evaluated all seven combinations of sequence, structure and PLM evidence across the held-out test set by retaining only reference records supported by the active modalities and rebuilding candidate evidence cards under the same FARMER workflow (Supplementary Fig. 1b). For the furcatin hydrolase (Q75W17) case study, we compared the ranking of the experimentally annotated MF term GO:0033956 across these combinations (Fig. 3f, g).

### Identification and annotation of uncharacterised primate proteins

From 681,173 protein-coding records across seven primate T2T assemblies (human, chimpanzee, bonobo, gorilla, Bornean orangutan, Sumatran orangutan and crab-eating macaque)^3–5^, we initially selected genes with LOC-prefixed gene symbols in the RefSeq annotation together with non-LOC genes annotated only with uninformative product descriptions (such as the prefixes ‘protein FAM’ and ‘uncharacterized protein KIAA’ or generic placeholder titles denoting unknown function). Candidates with characterised homologues were then filtered out via BLASTP searches using identical thresholds (E-value ≤ 10^−5^ and query coverage ≥ 70%) against the seven-primate proteome, UniProtKB/Swiss-Prot (2026_02) and NCBI nr (2025-04-24). Next, a language model (GPT-5.6 Sol) reviewed active UniProtKB and UniParc records to exclude proteins with explicit functional annotations. Identical sequences were deduplicated within each species while retaining cross-species duplicates. Structures were predicted using SimpleFold 3B^42^, and candidates were filtered by structural confidence, retaining proteins with a full-chain mean pLDDT > 50 while rescuing those containing at least one Merizo or Chainsaw domain with mean pLDDT > 50^24, 25^. Together, this pipeline yielded a final set of 1,878 uncharacterised primate proteins.

FARMER was applied to these 1,878 candidates using updated reference databases (UniProtKB/Swiss-Prot 2026_03, PDB100 250101, AlphaFold DB Swiss-Prot v6 and the 26 July 2026 GO release). For this analysis, FARMER retained up to 50 sequence hits, 50 structure hits per full-chain or domain search per database and 20 neighbours per PLM, compiling functional descriptions and GO annotations from up to 32 unique UniProt records across sequence and structure hits alongside GO annotations from the PLM neighbours.

### Comparison against human references

Sequence similarity to human proteins was assessed by searching each candidate against the T2T-CHM13v2.0 RefSeq proteome (GCF_009914755.1) using BLASTP (v2.16.0+; E-value ≤ 10^−5^), retaining the top hit by bit score. For structural similarity, we first used Foldseek (sensitivity 9.5) to retrieve up to 200 candidate structures from the human AlphaFold DB v6, and then aligned them to the query using TM-align^8, 32, 43^. We retained the hit with the highest minimum TM-score, defined as the smaller of the query- and target-normalised TM-scores. To compare similarity distributions across non-human primates, we computed the pairwise two-sample Kolmogorov–Smirnov (KS) distance, defined as the maximum absolute difference between the empirical cumulative distribution functions of two species. KS distances were averaged across all 15 species pairs (*n* = 1,035 proteins scored in both modalities).

### Semantic consistency and report specificity

To evaluate prediction consistency across identical sequences, we measured pairwise semantic similarity across all 250 unordered protein pairs within the 124 identical-sequence groups. Within each GO aspect, the information content (IC) of term t was defined as *IC* (*t*) *=*− ln *p* (*t*), where *p* (*t*) is the empirical frequency of t across the ancestor-expanded top-20 prediction profiles. Pairwise term similarity was measured by Lin similarity^44^:

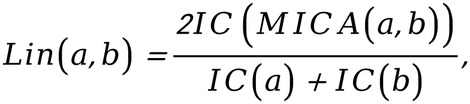

where *MICA* (*a,b*) denotes the most informative common ancestor of terms *a* and *b*. For top-*k* predicted term sets *A* and *B* (*k =1,…,20*), weighted Lin best-match average (Lin-BMA) was computed as

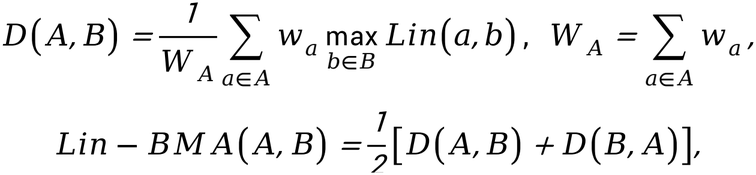

using the final Jev scores as weights *w*_a_ and averaging across all 250 pairs.

For score-stratified specificity analysis, each protein was represented by its maximum final score across MF and BP terms (assigned 0 if no GO candidates were retrieved) and grouped into four score intervals (S ≤ 0.4, 0.4 < S ≤ 0.6, 0.6 < S ≤ 0.8 and S > 0.8).

## Acknowledgements

This work was supported, in part, by National Natural Science Foundation of China grants (32625024, 32621004, 32370658 and W2623001 to Y.M.) and the National Key Research and Development Program of China (2025YFC3410300 to Y.M.); by the “Shuguang Program” supported by Shanghai Education Development Foundation and Shanghai Municipal Education Commission (25SG17), the Natural Science Foundation of Chongqing, China (CSTB2024NSCQ-JQX0004), the New Cornerstone Science Foundation through the XPLORER PRIZE, the Shanghai Qiyuan Innovation Foundation and the Zhongying Young Scholars Program to Y.M. The authors thank Shanghai Innovation Institute for providing GPU computing resources that supported the experiments in this study.

## Data and code availability

The source code for FARMER is publicly available on GitHub (https://github.com/zzrddq123/FARMER). Reference databases and curated datasets used in this study are available on Hugging Face (https://huggingface.co/datasets/zzrddq123/FARMER-Reference-Database). All underlying public databases and primate T2T genome assemblies are publicly accessible from their respective repositories (Methods).

